# Yeast colonies are living yield-stress fluids whose rheology sets their expansion dynamics and is a target of selection

**DOI:** 10.64898/2026.12.03.770913

**Authors:** Sotoodeh Rassouli, Katie Randolph, Gabriele Manganelli, Sarah Hormozi, Andrea Giometto

## Abstract

Many microbial species are non-motile, so their colonies expand on surfaces through cellular growth and the mechanical redistribution of biomass. How the material properties of a colony govern this process, and whether those properties are themselves subject to natural selection, remain largely unknown. Here we show that colonies of the budding yeast *Saccharomyces cerevisiae* behave mechanically as shear-thinning, yield-stress fluids, and we develop a first-principles continuum-mechanics model that couples their rheology to nutrient-limited growth. Using measured material and growth properties, the model quantitatively reproduces radial expansion dynamics and the pattern of nutrient depletion in the substrate. The model shows that expansion speed depends on material properties as well as growth traits, raising the possibility that selection could act on colony rheology. We tested this with an evolution experiment in which replicate populations were selected for faster colony expansion, and found that all evolved lineages expanded faster than their ancestor; a clone isolated from one evolved population had substantially lower yield stress and modestly lower growth rate and volumetric yield on glucose. Simulations using the measured ancestral and evolved traits, together with a complementary scaling theory in the companion paper, show that reduced yield stress more than compensates for reduced growth rate, accounting for its faster expansion. These results demonstrate that changes in colony rheology can contribute to adaptation during surface colonization, even when accompanied by unfavorable changes in cellular growth traits.

## Introduction

Across natural, host-associated, and engineered environments, microorganisms often inhabit dense, surface-attached aggregates such as colonies and biofilms [1, 2]. These structures are widespread, ranging from microcolonies in soil pores and host microbiomes (e.g., dental plaque) to biofilms in industrial settings such as wastewater treatment reactors and biofouling layers. Unlike planktonic laboratory cultures, in which cells are suspended and interact primarily through the exchange of metabolites and competition for resources, cells in these dense communities remain in persistent physical contact with their neighbors, cannot rearrange independently, and typically experience heterogeneous access to nutrients [3–10]. These physical constraints are likely to shape not only how such communities grow, but also how natural selection acts within them [7, 11, 12], much as fluid flow can alter competition and fixation in advected populations [13–15]. Experiments with well-mixed microbial populations in the laboratory have enabled quantitative tests of evolutionary theory by tracking adaptation, lineage dynamics, and competition over many generations [16–18]. In these settings, relative reproductive fitness can be operationally measured from changes in genotype frequencies during direct competition, connecting growth and survival across the serial-transfer cycle to competitive success [16, 17, 19]. Well-mixed populations can still support biological interactions, including the exchange of secreted metabolites, toxin production, and frequency-dependent cooperation or competition. However, individuals in these populations inhabit a spatially homogeneous environment and are not persistently mechanically coupled to specific neighbors. Thus, the evolutionary success of a genotype is often described primarily in terms of its relative growth and survival, resource-use strategy, and ecological interactions with competing genotypes [18, 20, 21]. By contrast, much less is known about growth and evolution within dense microbial aggregates.

When non-motile microorganisms proliferate under crowded conditions, population expansion does not occur through the dispersal of individual cells. Instead, cell division generates forces that push neighboring cells outward, so the population spreads as a collectively expanding, living material. Previous work has shown that such mechanical interactions can dampen the fitness differences expected from growth rate: slower-growing strains can be carried along at the frontier [7, 12], and faster-growing strains increase in frequency more slowly than expected from their intrinsic growth advantage [7], reducing the effective strength of natural selection. Fitness, the expected change in a lineage’s frequency over a selection cycle, is thus not intrinsic to a genotype but depends on the environment in which selection acts, and in a crowded population that environment includes the population itself. Competitive outcomes therefore depend not only on cellular growth rates but also on how growth-generated forces are transmitted through the population.

Because these forces are transmitted through millions of tightly packed cells, the colony is naturally described as a continuous material, with bulk properties such as stiffness and resistance to flow that can be measured directly [22] and that, together with growth, shape how it spreads [10, 23]. Many different cellular changes, in adhesion, cell shape, or extracellular matrix, can converge on the same bulk behavior. This perspective raises a central question: *how do the material properties of colonies control their morphology and expansion dynamics, and ultimately evolutionary adaptation to crowded population expansion*? Answering it requires identifying which coarse-grained physical parameters govern spreading and how selection may act upon them.

Surface-attached microbial colonies growing on nutrient agar provide an experimentally tractable realization of this process [7, 8, 24–28], in which colony expansion can be measured directly and related to the material properties of the colony that govern its spreading. Existing continuum models, however, do not offer an adequate description of that material. They typically treat colonies as viscous, Newtonian fluids, either as thin films or in the depth-averaged, Darcy-type form that follows from thin-film theory [7, 27–30], precluding non-Newtonian behaviors that may be central to colony spreading, as shown below. A colony-level description nonetheless remains appropriate: cellular traits such as adhesion, cell shape, or extracellular matrix composition can influence spreading through their effects on the colony’s macroscopic mechanical behavior, and different cellular changes can converge on similar behavior, making the material properties of the colony a natural level at which to connect cellular traits to spreading and evolutionary competition at the frontier.

To examine how the material properties of a colony, in concert with the growth traits of its constituent cells, shape its spreading and evolutionary competition at the frontier, we quantify the rheological properties of budding yeast colonies and characterize how they expand radially and thicken vertically as the underlying nutrient is locally depleted. We then develop a continuum framework in which colonies are modeled as thin films of a yield-stress fluid, coupling colony rheology to nutrient-limited growth, and validate this framework against these experimental measurements of colony morphology, expansion dynamics, and nutrient depletion. In the companion paper [31], we use the same framework to derive scaling estimates, valid for one-dimensional traveling fronts, of how expansion speed depends jointly on rheological and growth parameters, generating the hypothesis that adaptive evolution favoring faster colony expansion can act on material properties in concert with growth traits.

We test this hypothesis directly with an evolution experiment in which replicate yeast populations were selected for faster colony expansion over multiple rounds of growth. All evolved populations expanded faster than their common ancestor, and a clone isolated from one of them showed substantially altered rheological properties alongside a reduction in growth rate and volumetric yield. Using our framework, we show that this combination of trait changes is sufficient to produce the observed increase in expansion speed, indicating that the material properties of a microbial colony can be a target of natural selection during surface colonization.

## Results

### Yeast colonies are shear-thinning, yield-stress fluids

Before we could ask how colony expansion depends on material properties, we first needed to establish what kind of material a yeast colony actually is. We therefore quantified the bulk mechanical response of colonies of the budding yeast *Saccharomyces cerevisiae* using a parallel-plate rheometer, and found that they behave as a viscoplastic material.

To show the plastic transition at small applied shear stresses, we performed creep tests in which constant shear stresses of different magnitude were applied and the resulting strains were monitored over time. Below a critical stress, colonies deformed only transiently and reached a steady strain, whereas above this threshold deformation proceeded continuously, indicating a finite yield stress [32] characteristic of viscoplastic materials (Fig. 1A). We then measured steady-state flow curves by imposing a range of shear rates and recording the resulting stresses (Fig. 1B). The apparent viscosity decreased with increasing shear rate, indicating a shear-thinning behavior. The stress–strain-rate relation was well described by a Herschel–Bulkley constitutive relation [32, 33],

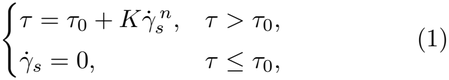

with yield stress *τ*_0_ = 3.3 ± 0.7 Pa, consistency *K* = 23 ± 4 Pa s^*n*^, and flow index *n* = 0.72 ± 0.03 (Fig. 1B)^1^ characterizing wild-type colonies, where errors indicate standard deviations across replicates. Here, 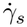 denotes the shear rate. The yield stress *τ*_0_ measured here corresponds to colony material harvested from plates and sheared without access to nutrients (Methods). In dense suspensions, a yield stress is commonly attributed to jamming of the particles [32]; in cell packings, adhesion and extracellular material may also contribute, and the origin remains to be established.

**Fig 1.**
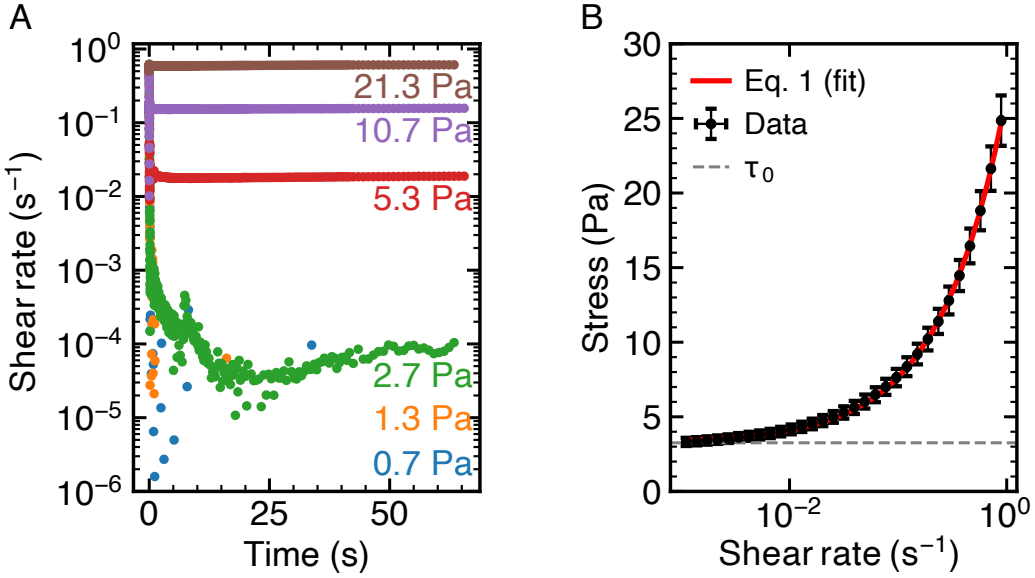
Rheological characterization of wild-type colony material harvested from plates. (A) Creep response showing the shear rate following the application of the indicated stresses. (B) Mean flow curve obtained from seven independent samples, each subjected to a shear-rate ramp in a parallel-plate rheometer. Black symbols show the mean stress at each shear rate, with error bars representing the standard error of the mean. The red line shows Eq. (1) evaluated using the mean values of the fitted parameters, and the gray dashed line indicates the corresponding yield stress, *τ*_0_.

These measurements establish that yeast colonies possess yield-stress and shear-thinning rheology, placing them beyond the reach of a Newtonian description.

### Colony growth dynamics: radial expansion and vertical thickening

We next quantified how colonies expand in space during growth, monitoring both colony height profiles and radii over time (Fig. 2). Cells were inoculated in small droplets at the center of nutrient agar plates and imaged periodically over multiple days. Vertical height profiles were measured by focusing at the top surface of colonies using reflected light and a zoom microscope with calibrated, motorized vertical axis and stage; the same images were used to extract the radial extent of each colony. Because the inoculum dries as a droplet, evaporation-driven flow concentrates cells within a narrow annulus near its edge, a coffee-ring effect [34] that seeds a volcano-like rim (Fig. 2A) persisting throughout the experiment: direct evidence that colony morphology retains a lasting memory of the initial deposition geometry. This persistence is consistent with the viscoplastic behavior identified by rheological measurements. Colonies expand far more laterally than vertically: shown at true aspect ratio (Fig. 2B), a colony that has spread over 40 mm in diameter is only about 1 mm tall.

**Fig 2.**
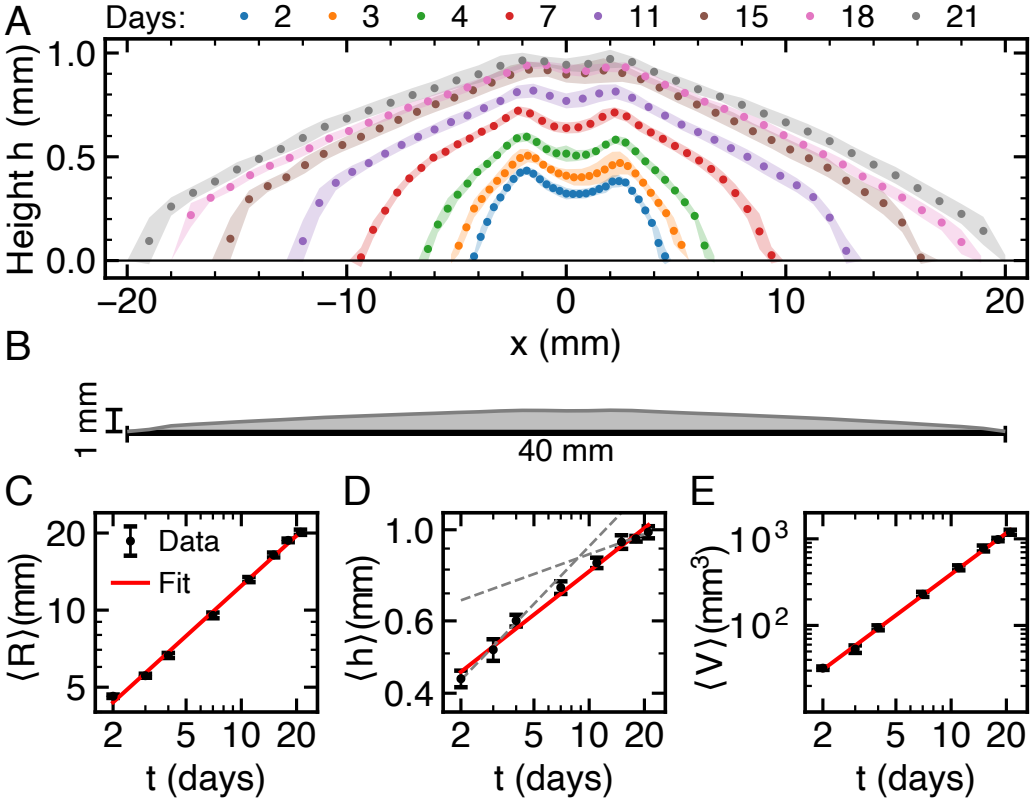
Time evolution of wild-type colony morphology. (A) Mean height profiles *h*(*x*) at the indicated times along a colony diameter, with shaded regions representing the standard deviation across independent colonies. (B) Day-21 height profile with *x* and *h* coordinates in the same scale to emphasize the true aspect ratio of colonies. (C–E) Time evolution of the mean radius ⟨*R*⟩, maximum height ⟨*h* ⟩, and volume ⟨*V*⟩, respectively. Symbols denote measured mean values with error bars corresponding to the standard deviation across independent colonies; solid red lines show power-law fits to the full data sets. In (D), the dashed grey curves show power-law fits to the first three and last three height data points, respectively, extended across the full time range to highlight the curvature in the temporal evolution of colony height.

Colonies expanded radially in a reproducible manner across replicates, with the radius increasing continuously throughout the experiment (Fig. 2C). The radial expansion was not linear in time but was well described by a power law, *R*(*t*) ∝ *t*^*α*^, consistent with power-law expansion reported for other microbial colonies [35, 36]. For the reference plate geometry (circular plates with *R*_plate_ = 43 mm), we obtained *α* = 0.68 *±* 0.02. To examine how the lateral extent of the substrate affects radial expansion, we performed an independent experiment^2^ in circular plates of varying radius, keeping the agar height fixed. The expansion exponent increased systematically with plate size: *α* = 0.53*±* 0.02, 0.55*±* 0.01, and 0.63 *±*0.01 for *R*_plate_ = 17, 26, and 43 mm, respectively, indicating that radial expansion depends systematically on plate size, consistent with earlier depletion of the glucose reservoir in smaller plates, which contain less glucose in total at fixed agar height.

Colony height also increased progressively throughout the experiment (Fig. 2D). Although its overall increase is approximately described by a power law, *H*(*t*) ∝ *t*^*δ*^, with an average exponent *δ* = 0.35 *±*0.02, the data show systematic curvature on log–log axes.

The total colony volume, a measure of the colony’s wet biomass, also increased approximately as a power law (Fig. 2E), *V* (*t*) ∝ *t*^*θ*^, with exponent *θ* = 1.58 *±* 0.03 *>* 1. Volume growth combines radial expansion and vertical thickening: writing *V* (*t*) = *πR*(*t*)^2^*H*(*t*)*S*(*t*), where *S*(*t*) is a dimensionless shape factor, gives *θ* = 2*α* + *δ* when the shape factor is constant. The fitted exponents are close to, but do not exactly satisfy, this relation, consistent with changes in colony shape during growth. The three exponents thus describe geometrically related aspects of colony expansion. The volumetric yield on glucose, *Y* (Table 1), defined as the colony volume produced per unit mass of glucose consumed, was determined by dividing the final colony volume by the total glucose initially in the plate, with glucose the limiting nutrient under our conditions.

**Table 1.** Dimensional parameter values used in the wild-type reference simulations. Values were measured experimentally, taken from the literature, or assumed as indicated.

| Parameter | Value | Reference |
|---|---|---|
| *r<sub>max</sub>* | 0.4 h<sup>−1</sup> | [7] |
| *k<sub>M</sub>* | 2 · 10<sup>−5</sup> g glucose/mL | [38] |
| *Y* | 1500 mm<sup>3</sup>/(g glucose) | Measured |
| *λ*<sub>0</sub> | 0.14 | Calibrated |
| *D* | 5.77 · 10<sup>−6</sup> cm<sup>2</sup>/s | [39] |
| *c*<sub>∞</sub> | 0.02 g glucose / mL | Measured |
| *h<sub>gel</sub>* | 4.3 mm | Measured |
| *ρ* | 1.1 g/cm<sup>3</sup> | Cell density [40] |
| *g* | 9.81 m/s<sup>2</sup> | Standard value |
| *γ* | 0.072 N/m | Assumed equal to water |
| *K* | 23 Pa s<sup>*n*</sup> | Measured |
| *n* | 0.72 | Measured |
| *τ*<sub>0</sub> | 3.3 Pa | Measured |
| *β* | 0.001 mm | See text |

Colonies are conventionally grown with the agar surface facing downward, to prevent condensation on the lid from dripping onto the plate. We asked whether this choice affects colony morphology. Within a few days colonies reach a lateral extent of several millimeters, exceeding the capillary length 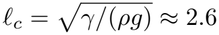 mm. Over the colony interior, gravity’s contribution to the pressure gradient therefore becomes comparable to, and eventually exceeds, that of capillarity, although at the sharply curved advancing front capillarity still dominates (see modeling section below). Because the colony is a yield-stress material, however, this does not by itself imply sustained deformation: the resulting stress must also exceed *τ*_0_ to induce yielding and flow. Estimating the gravitational stress in the colony interior as *τ*_grav_ ∼ *ρgh*^2^*/R*, with *R* ∼ 17 mm and *h* ∼ 1 mm, gives ∼ 0.6 Pa, below *τ*_0_; capillary stresses there are smaller still. At the colony edge, where the height varies over distances shorter than *ℓ*_*c*_, capillarity dominates the stress that drives spreading, but gravity still contributes a smaller share, adding to or opposing capillarity depending on orientation (SI). We therefore grew replicate colonies with the agar surface facing either downward, as in all other experiments, or upward. Because water vapor evaporating from the gel surface is buoyant, it rises away from an upward-facing surface, but tends to linger against a downward-facing one, so the gel may retain more moisture when inverted; this difference in gel hydration is a potential confound, distinct from gravity’s direct mechanical effect on the colony, to which we return below. After 15 days, colonies grown facing downward were 9% *±* 1% taller and expanded 1.4% *±* 0.6% less in radius than those grown upright, across 9 replicate pairs (Fig. 3), a modest but measurable effect of growth orientation.

**Fig 3.**
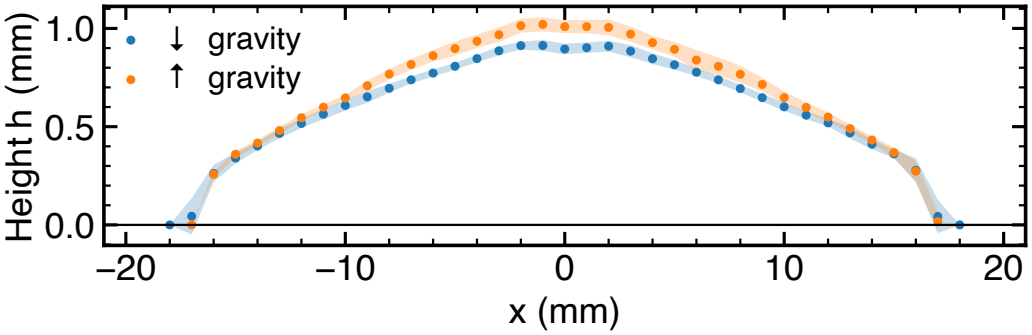
Colony morphology is modestly sensitive to growth orientation. Mean height profile *h*(*x*) along a colony diameter after 15 days of growth, for colonies grown with the agar surface facing upward (blue) or downward (orange), so that gravity acted in opposite directions relative to the colony. Shaded regions indicate the standard deviation across *N* = 9 independent colonies per orientation.

### Nutrient depletion beneath the colony localizes growth to the frontier

Colony growth is fueled by nutrient uptake from the agar gel, in which glucose is initially distributed uniformly. We thus measured glucose distributions in the agar after 7 and 14 days of growth, at positions spanning the colony interior and the surrounding uncolonized agar (Fig. 4; Methods).

**Fig 4.**
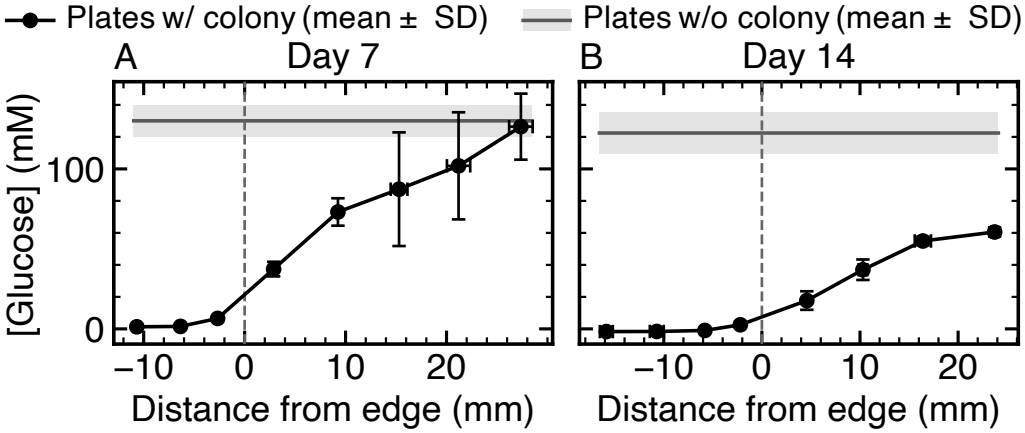
Glucose concentration profiles as a function of signed distance from the colony edge for colonies grown for 7 days (A) and 14 days (B). Each point represents the mean glucose concentration measured at the corresponding distance across three independent colonies, with error bars indicating the standard deviation. The horizontal line denotes the mean glucose concentration measured in plates without colonies, with the shaded region indicating the corresponding standard deviation.

Glucose was strongly depleted beneath the colony interior. Concentrations there were below the detection limit, indicating that the cells had consumed nearly all of the available glucose in the underlying substrate. In contrast, glucose levels increased with distance from the colony edge. Thus, rapid growth supported by glucose is expected to be concentrated near the expanding boundary. Comparison with the temporal evolution of colony height (Fig. 2) suggests that growth can continue in the colony interior even after local glucose concentrations have fallen below the detection limit. This continued growth may be supported by alternative carbon sources: rapidly growing *S. cerevisiae* cells ferment glucose to ethanol [37], which can be reutilized once glucose becomes limiting, potentially sustaining slower growth in glucose-depleted regions of the colony. More broadly, yeast colonies are known to differentiate metabolically as nutrients become spatially depleted, with cells in the glucose-exhausted interior adopting distinct metabolic and stress-response states relative to those at the growing periphery [4].

Using these experimental measurements as constraints, we now turn to modeling the mechanical principles governing colony expansion. We incorporate the measured rheology and growth dynamics into the model and ask how these experimentally constrained material properties and growth processes give rise to the observed colony expansion. We do not explicitly model ethanol production and subsequent respiration, which would introduce additional metabolic and transport variables and parameters that are challenging to characterize experimentally. Instead, the experimentally observed growth dynamics are taken as inputs to the mechanical model, allowing us to focus on the physical mechanisms underlying colony expansion.

### A continuum model for colonies as growth-driven thin films

To connect measurable material properties to colony-scale expansion, we developed a continuum description in which a surface-attached colony is treated as a thin film of living material that grows while spreading laterally under capillary and gravitational stresses. Because colony thickness is small compared to its lateral extent, we describe colony morphology by a height field *h*(**x**, *t*), where **x** denotes coordinates along the agar surface. In this framework, colony expansion arises from two coupled processes: (i) biomass production localized near the colony-agar interface, which increases local thickness, and (ii) mechanically driven flow within the colony, which redistributes biomass and advances the colony edge.

The evolution of the height field follows from mass conservation. Let **u**(**x**, *z, t*) be the velocity field within the colony, and define the depth-integrated lateral flux

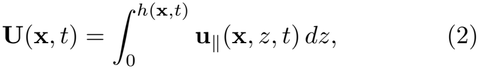

where **u**_∥_ is the velocity component parallel to the substrate. The colony height then evolves according to

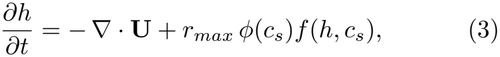

where ∇ denotes gradients along the substrate, *r*_*max*_ is the maximal growth rate, *φ*(*c*_*s*_) is a saturating function describing how growth depends on glucose concentration (modeled here via Monod growth kinetics *φ*(*c*_*s*_) = *c*_*s*_*/*(*c*_*s*_ + *k*_*M*_ ) with half-saturation constant *k*_*M*_ ), and *c*_*s*_(**x**, *t*) is the glucose concentration at the agar surface beneath the colony. The factor *f* (*h, c*_*s*_) captures the empirically observed fact that growth becomes progressively confined to a finite metabolically active layer as colonies thicken [9, 23, 41], consistent with limited nutrient penetration into dense biomass; in the simplest case *f* (*h, c*_*s*_) ≃ *h* for thin colonies and large *c*_*s*_, and saturates for *h* larger than an effective penetration depth that varies with the glucose concentration at the agar surface.

Eq. (3) is a thin-film description of a growing colony: it naturally separates *growth* (the source term) from *mechanics* (the flux term) and emerges from mass conservation applied to a thin living material growing on a surface. Colony rheology enters through the constitutive relation that determines **U** from the local pressure gradients and film thickness. In lubrication form [42], the pressure is set by surface tension and hydrostatics,

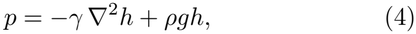

where *γ* is the surface tension of the aqueous film wetting the colony surface, taken to be that of water because the colony and the surrounding agar are wetted by a continuous film of aqueous medium. Gradients in curvature and height thus generate the stresses that drive lateral flow.^3^ Eq. (4) is written for a colony resting on top of the agar; for colonies grown on inverted plates, as in all experiments and simulations unless stated otherwise, the hydrostatic term changes sign, *p* = *−γ*∇ ^2^*h −ρgh* (SI). The flux **U** is therefore a local functional of *h* and its spatial derivatives, whose specific form depends on the colony’s rheology and its interactions with the substrate (e.g., effective slip or friction).

The form of **U** is derived from lubrication theory in the companion paper, using the measured Herschel–Bulkley rheology of yeast colonies as the constitutive law:

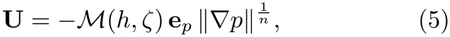

where **e**_*p*_ = ∇ *p/* ∥∇ *p*∥ points in the direction of increasing pressure, and the mobility

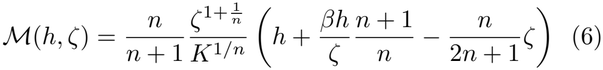

depends on the film thickness *h*, the thickness *ζ* of the *yielded* layer adjacent to the substrate (defined below), and the slip length *β* associated with a Navier-slip condition at the colony–agar interface [43], **u** _∥_|_*z*=0_ = *β ∂*_*z*_**u**_∥_| _*z*=0_, which lets the colony slide over the agar at a speed proportional to the basal shear rate. The slip length of yeast colonies on agar has not been measured; previous biofilm models have imposed either zero tangential stress at the substrate, describing sliding, or no slip, describing strong adhesion [29, 44]. We use *β* = 1 *µ*m as a reference value and show below that expansion is insensitive to its value. The yielded thickness is

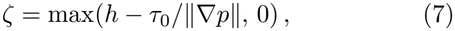

measured upward from the colony-agar interface. Where *ζ ≃ h*, nearly the entire colony thickness is yielded; where 0 *< ζ < h*, only a basal layer of thickness *ζ* shears, while the overlying material moves as an unsheared plug at leading order. When the stress induced by the pressure gradient remains below the yield stress *τ*_0_ throughout the film (*ζ* = 0), the mobility vanishes and the colony does not flow locally. For a Bingham fluid (*n* = 1) without slip (*β* = 0), this flux reduces to the thin-film equations previously used to describe the capillary- and gravity-driven spreading of yield-stress droplets [45].

The height dynamics in Eq. (3) are coupled to glucose diffusion in the agar, with uptake by the colony prescribed as a diffusive flux at the colony-agar interface (*z* = 0),

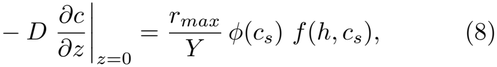

where *D* is the glucose diffusivity in the agar medium, and *Y* is the volumetric yield on glucose. No-flux conditions are applied at the agar bottom and plate boundary.

Together, Eqs. (3)–(8) define a minimal continuum framework in which microbial colonies behave as *living materials*: nutrient-dependent growth generates biomass, while the resulting mechanical stresses drive flow and spreading. General, rheology-independent constraints on this framework and its traveling-wave solutions are derived in the companion paper. In the following sections, we test this framework’s numerical predictions against experimental measurements of colony expansion and morphology, nutrient depletion, and gravitational effects. Numerical simulations, together with a complementary scaling analysis in the companion paper, then predict that adaptive changes to colony material properties, rather than to growth traits alone, can produce faster colony expansion, a prediction we test with an evolution experiment in which we selected colonies for faster expansion.

### Comparison with experiments

To compare the model with experiments, we numerically integrated the full three-dimensional problem with finite agar thickness and radial geometry (Methods). The minimal closure *f* (*h, c*_*s*_) = *h*, used in the companion manuscript to analyze traveling-wave solutions, predicts unrealistically rapid vertical growth when glucose is abundant. Experimentally, colony height instead increases sublinearly with time and eventually slows (Fig. 2D). This saturation follows from a balance between glucose diffusion and cellular uptake *within* the colony biomass itself [8, 41] (distinct from the diffusion-uptake balance within the agar that sets *c*_*s*_). Glucose diffuses vertically into the colony with effective diffusivity *D*_*c*_ and is consumed at a maximal volumetric rate *q*_*max*_ = *r*_*max*_*/Y* following Monod kinetics, so only a finite basal layer of the colony remains metabolically active, with thickness set by the balance between diffusion and uptake,

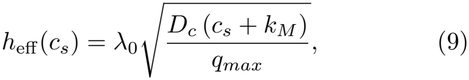

where *λ*_0_ is a dimensionless prefactor.^4^ Rather than resolving the full vertical nutrient profile inside the colony, we incorporate this phenomenologically as a growth closure,

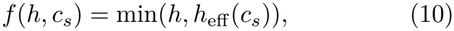

which grows linearly for thin colonies or abundant glucose (*h ≪ h*_eff_) and saturates once colony thickness exceeds the active layer (*h ≫ h*_eff_). The single free parameter *λ*_0_ was calibrated by varying its value until the asymptotic colony height predicted by the simulations matched the experimentally measured value, giving *λ*_0_ = 0.14; because *h*_eff_ depends on *r*_*max*_ and *Y* through *q*_*max*_, the active-layer thickness adjusts whenever these growth parameters are varied below, with *λ*_0_ held fixed. This corresponds to an active-layer thickness of *h*_eff_ *≈* 55 *µ*m at the initial glucose concentration, decreasing to *≈* 2 *µ*m (roughly a single cell layer) once glucose is depleted, for the wild-type growth parameters. All results below use the full three-dimensional model with this closure.

#### Colony morphology and nutrient depletion

The simulated colonies developed morphologies qualitatively similar to those observed experimentally (Fig. 5A). Experimentally, the coffee-stain redistribution concentrates cells within a *∼* 100 *µ*m-wide ring near the inoculum edge, a size comparable to our grid size and therefore not fully resolved in the simulations. Simulated glucose profiles in the agar (Fig. 5B) reproduced the measured radial depletion pattern (Fig. 4). From day 7 onward, glucose was nearly fully depleted beneath the colony interior. At earlier times, glucose concentration recovered toward its initial value near the plate edge, and this recovery became less pronounced as time proceeded, consistent with experiments. The vertical structure of this depletion, shown in the inset of Fig. 5A, is consistent with efficient diffusion of glucose across the thin agar depth relative to its much larger radial extent: away from the colony edge, iso-concentration contours in the (*r, z*) plane are nearly vertical, indicating that glucose is nearly uniform with depth at fixed radius. Near the colony edge, however, the contours bend visibly, reflecting lateral diffusion of glucose beneath the advancing front.

**Fig 5.**
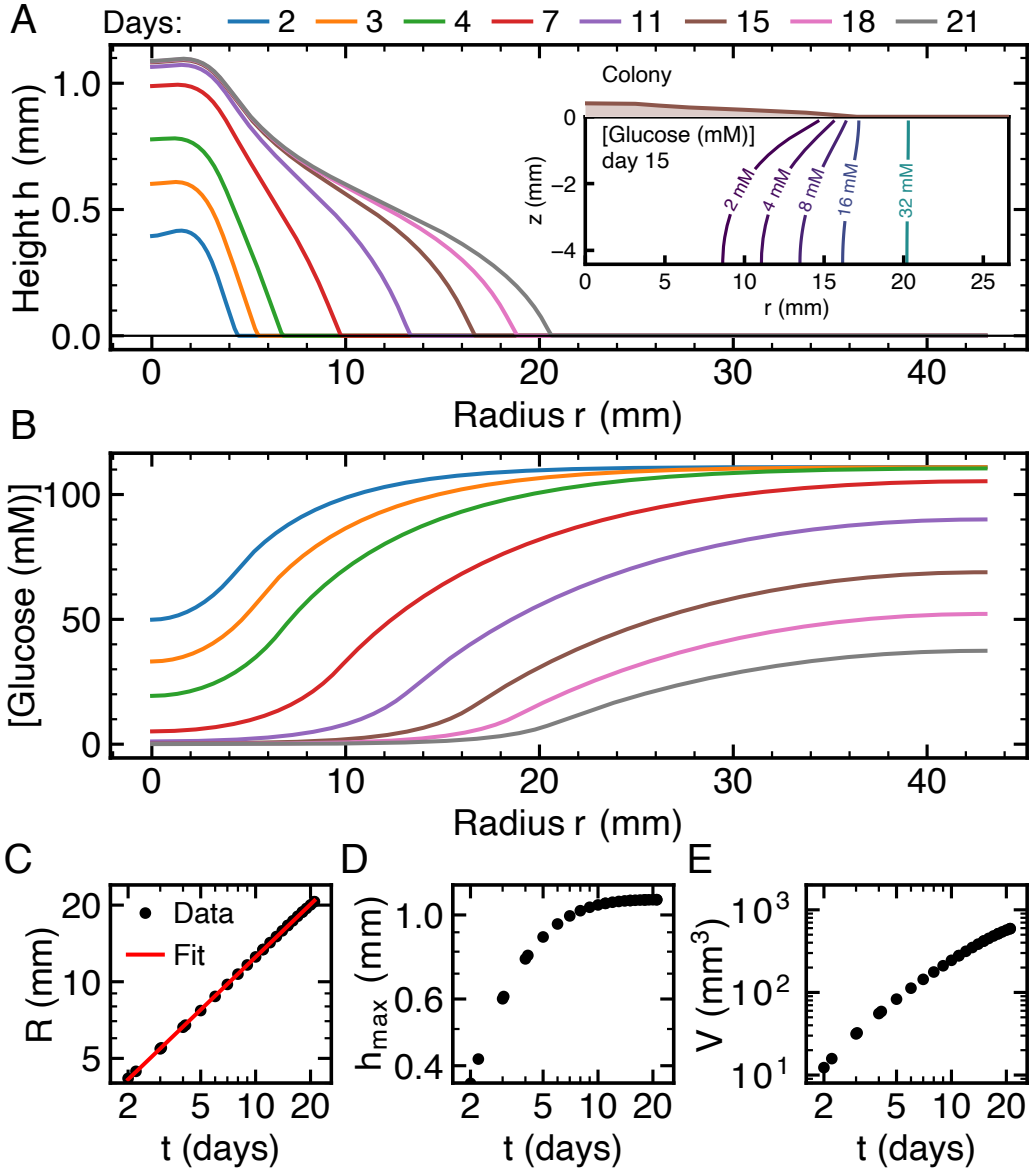
Simulated colony growth dynamics. (A) Height profiles *h*(*r*) at the indicated times (days). Inset: glucose concentration (mM) in the (*r, z*) plane of the agar at day 15 (contour lines, labeled), with the corresponding colony height profile shown above for reference (schematic silhouette, not to scale). (B) Glucose concentration, averaged across the depth of the agar column, at the same times. (C–E) Colony radius *R*, maximum height *h*_*max*_, and volume *V* as functions of time (log–log axes), shown from day 2 onward. In (C), black points are simulation data and the red line is a power-law fit *R ∝ t*^*α*^.

#### Expansion dynamics

The simulated radial expansion dynamics quantitatively reproduce the experimental measurements. The colony radius follows a power-law dependence on time, 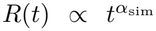, with an exponent *α*_sim_ = 0.69 *±* 0.01, consistent with the experimentally measured value, *α* = 0.68 *±* 0.02 (Figs. 2C and 5C). The agreement extends to the dependence of the expansion exponent on plate size, with both simulations and experiments exhibiting slower radial expansion in smaller plates. Thus, the experimentally constrained growth and rheological properties, together with nutrient transport, are sufficient to reproduce the observed radial expansion dynamics.

In contrast, the maximum colony height and volume grow with more pronounced curvature over time than observed experimentally (Figs. 2D,E and 5D,E): while both the experimental and simulated *h*_*max*_(*t*) and *V* (*t*) deviate somewhat from a single power law, this deviation is substantially larger in the simulations. This suggests that while the model captures the dominant radial expansion dynamics, it does not fully reproduce the more subtle vertical growth and biomass accumulation kinetics. This discrepancy may reflect, in part, the simplification of the growth term, which does not explicitly account for ethanol production and subsequent respiration as an alternative carbon source.

#### Simulations partially capture the modest orientation-dependence observed experimentally

As noted above, capillarity dominates gravity at the sharply curved advancing front, whose characteristic width *ℓ*_*yield*_ *≈* 0.7 mm is set by a balance between capillary stress and the yield stress (see companion paper); gravity nevertheless contributes a smaller share of the stress there, adding to or opposing capillarity depending on orientation (SI). Consistent with this, full three-dimensional simulations run with gravity reversed predicted differences in peak colony height and radius of 2% and 0.9% between orientations, respectively (Fig. 6), with colony volumes differing by only *≈* 1%; the height difference is thus close to the *≈* 2% expected from the radius difference at fixed volume (*V ∝ R*^2^*H*). The predicted radius difference (0.9%) was comparable to the experimental value (1.4% *±* 0.6%), but the measured height difference (9% *±* 1%) is several times larger than the *≈* 3% implied by that radius difference at fixed volume. This excess height could reflect the orientation-dependent gel hydration noted above, a confound not captured by the model. It could also indicate that growing colonies are more fluid than their measured bulk rheology suggests, so that gravitational stresses deform the colony interior more than predicted; we return to this possibility in the Discussion.

**Fig 6.**
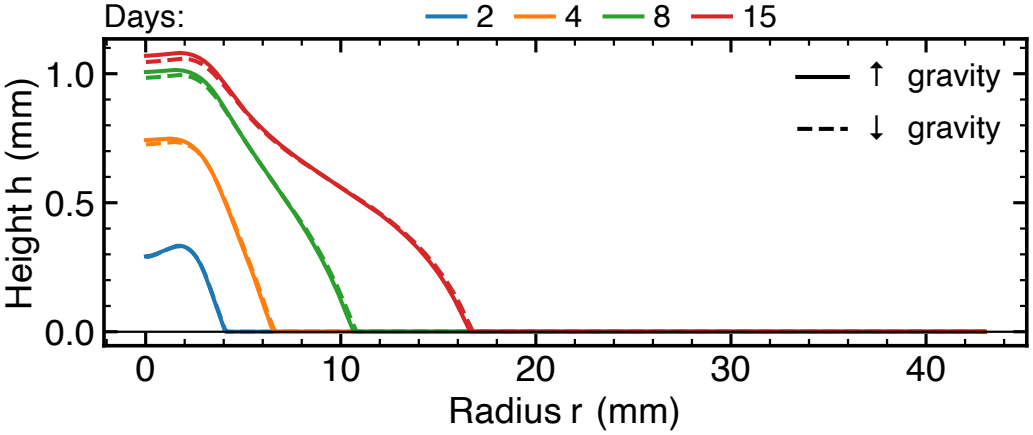
Simulated colony morphology shows a modest dependence on the orientation of gravity. Dashed lines show colonies facing upward, whereas solid lines show colonies facing downward.

#### Sensitivity to growth and rheological parameters

To test how simulated colony expansion dynamics vary with model parameters, we independently varied the maximal growth rate *r*_*max*_, volumetric yield *Y*, yield stress *τ*_0_, consistency index *K*, surface tension *γ*, shear-thinning exponent *n*, and slip length *β* around the wild-type (WT) parameter combination, holding all other independently specified parameters fixed (Fig. 7). For each parameter *p*, we quantified expansion speed as the average radial growth rate *dR/dt* over days 4–12 and summarized its sensitivity by the local power-law exponent *k*_*p*_, defined by 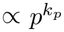 and estimated by fitting a straight line to log(speed) against log(*p*) across the values tested (Table 2).

**Table 2.** Sensitivity of simulated expansion speed to growth and rheological parameters, relative to the wild-type (WT) parameter combination. Expansion speed is the average *dR/dt* over days 4–12 of simulated growth. The sensitivity *k*_*p*_ is the slope of a weighted least-squares linear fit of log(speed) against log(*p*) across the values tested for each parameter *p*, each speed weighted by the standard error of its own fit to *R*(*t*); uncertainties are standard errors of the fitted slope. *R*^2^ *>* 0.99 for all parameters except *n* and *β* (*R*^2^ *>* 0.95), for which the speed barely changes.

| Parameter | WT value | Range tested | Sensitivity *k<sub>p</sub>* |
|---|---|---|---|
| *r<sub>max</sub>* | 0.4 h<sup>−1</sup> | [0.2 − 0.6] h<sup>−1</sup> | 0.44 ± 0.02 |
| *Y* | 1.5 mm<sup>3</sup>/mg | [1.0 − 2.0] mm<sup>3</sup>/mg | 0.39 ± 0.03 |
| *γ* | 0.072 N/m | [0.036 − 0.144] N/m | 0.29 ± 0.01 |
| *τ*<sub>0</sub> | 3.3 Pa | [0.825 − 6.6] Pa | −0.26 ± 0.01 |
| *n* | 0.72 | [0.52 − 0.92] | 0.08 ± 0.03 |
| *K* | 23 Pa s<sup>*n*</sup> | [10 − 40] Pa s<sup>*n*</sup> | −0.02 ± 0.01 |
| *β* | 1 *μ*m | [0.01 − 10] *μ*m | 0.005 ± 0.002 |

**Fig 7.**
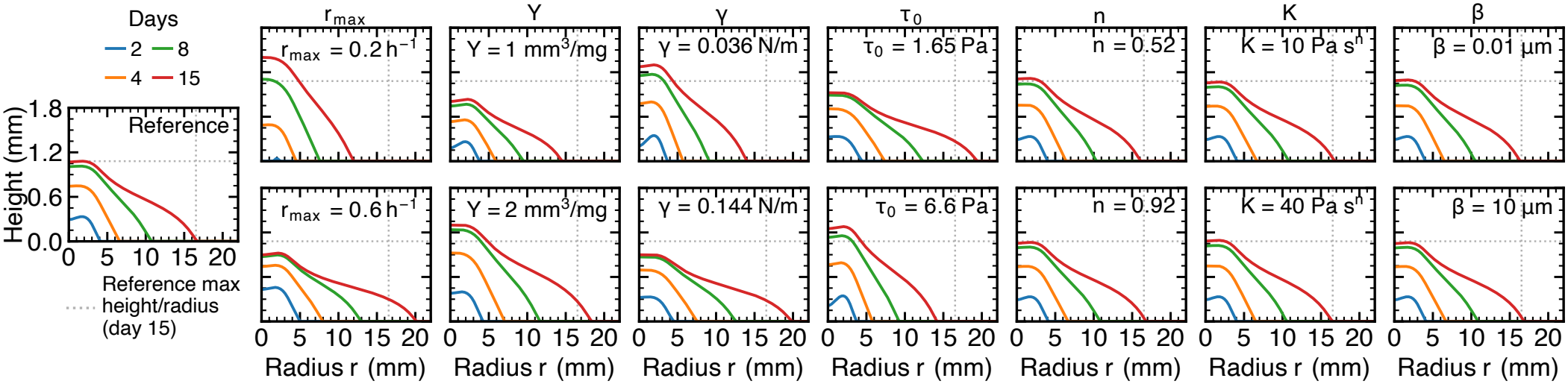
Simulated colony height profiles for parameter sweeps around the wild-type (WT) parameter combination, holding all other parameters fixed. Colors indicate time (days, as labeled). Dotted lines indicate the maximum height and radius of the reference simulation on day 15. Notably, *τ*_0_ and *γ* have approximately reciprocal effects on colony morphology: doubling the yield stress produces dynamics similar to roughly halving the surface tension, and vice versa. This correspondence is predicted by the traveling-wave theory in the companion paper, in which the yield-selected spreading length depends on these parameters through the ratio *γ/τ*_0_.

The fitted sensitivity exponents reflect the structure of the governing equations. Surface tension enters through the pressure (Eq. 4), setting the capillary pressure gradient available to drive and yield the colony, whereas the yield stress enters through *ζ* (Eq. 7), setting the threshold that this stress must exceed. Near the advancing front, where capillary stresses dominate, ∥ *∇p*∥ *∝ γ*, so yielding depends on the ratio *τ*_0_*/γ*: increasing *τ*_0_ and decreasing *γ* both hinder yielding. The scaling analysis of the companion paper makes this explicit, showing that the expansion velocity is governed by the yield-selected front width 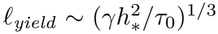, where *h*_*_ is the interior height of a traveling front, and therefore predicting equal-magnitude, opposite-sign dependences on *γ* and *τ*_0_. Consistent with this prediction, the fitted sensitivities satisfy 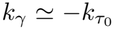 (Table 2), and doubling *τ*_0_ produces dynamics similar to roughly halving *γ* (Fig. 7).

The same traveling-wave analysis also explains the comparatively weak dependence on *K, n*, and *β*. These parameters enter primarily through the mobility of material that has already yielded, whereas the front width in the yield-stress-dominated regime is selected primarily by the balance between capillary stress and the yield threshold. As a result, *K, n* and *β* drop out of the leading-order yield-selected speed. In particular, varying the slip length over three orders of magnitude, from 0.01 to 10 *µ*m, changed the simulated expansion speed by only 4%, so the uncertainty in substrate slip has little effect on the predicted expansion.

Sensitivities to *r*_*max*_ and *Y* are weaker in the full model than the traveling-wave prediction (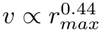 and *Y* ^0.39^, versus *r*_*max*_ and *Y* ^2*/*3^). Nutrient limitation at the front does not explain this difference: including it in the traveling-wave analysis predicts even stronger dependences (companion paper). Long-time simulations in large landscapes suggest instead that transient dynamics contribute substantially to this difference. In linear geometry, the fitted sensitivities approached the traveling-wave predictions as the simulations were extended, despite retaining the active-layer growth closure (Eq. 10) and the depth-resolved glucose field (SI, Eqs. S4–S5), rather than the simple closure *f* = *h* and depth-averaged glucose of the traveling-wave analysis. Three features of the transient, absent from the one-dimensional analysis, likely weaken the sensitivities to the growth traits *r*_*max*_ and *Y* while leaving the mechanical exponents largely unaffected: (i) colonies grow far thicker than *h*_*\**_; (ii) they draw on a finite nutrient reservoir; and (iii) radial geometry introduces a curvature correction, which enters only through the ratio *ℓ*_*yield*_*/R* and should therefore vanish as *R* grows.

Overall, the continuum model quantitatively reproduces the radial expansion dynamics and captures the main features of colony morphology and nutrient depletion observed experimentally. Some differences remain in the dynamics of colony height, including a weaker dependence on gravity than observed experimentally. The model nevertheless identifies yield stress as an important material parameter governing expansion speed under experimentally relevant conditions.

Because both growth traits (e.g., growth rate) and material properties (e.g., yield stress) can independently influence expansion speed, a natural question follows: *when a dense, non-motile population growing on a surface is under direct selection for faster spatial expansion, which of these does evolution actually act on?* We hypothesized that, because laboratory strains have been propagated for many generations in well-mixed liquid culture, they are already close to a physiological optimum for growth rate, leaving more room for adaptation to act on material properties once cells instead grow as a dense, surface-attached colony. We addressed this directly with an evolution experiment in which yeast colonies were selected for faster expansion across repeated transfers.

#### Colonies evolved to expand faster show reduced yield stress, shear-thinning, and growth rate

We evolved ten replicate, independent populations founded from a common ancestor (strain yAG48, carrying the mutation-rate-elevating allele *pol3-L523D* [46]) under repeated selection for expansion at the colony edge. Each population was founded by inoculating 2 *µ*L of a washed cell suspension, prepared from an overnight culture (Methods), at the center of a 1% YPD agar plate. After 10 days of radial expansion, cells were sampled from the colony edge with a sterile toothpick, resuspended in water, and used to inoculate (2 *µ*L) a fresh plate, restarting the expansion. This cycle was repeated for 12 transfers per population, so that only cells located at the expanding frontier at the end of each 10-day window contributed to the next round: lineages that expand more slowly than their neighbors fall behind the front and are excluded from the following transfer, imposing direct selection on expansion speed.

By the end of the evolution experiment, all ten populations expanded faster than the ancestor. We isolated a clonal strain, yKR16, from one of the evolved populations and measured its expansion speed relative to the ancestor by inoculating colonies of both strains side by side on the same plate (*N* = 12; Methods): yKR16 expanded 13% ±4% (mean ± SD) faster. We then characterized the rheological and growth properties of yKR16. The evolved clone showed a substantially reduced yield stress (*τ*_0_*/τ*_0,*anc*_ = 0.5 ±0.1), a modestly reduced maximal growth rate (*r*_*max*_*/r*_*max,anc*_ = 0.9 ±0.1), lower volumetric yield (*Y/Y*_*anc*_ = 0.8 ±0.1), and a higher flow index (*n* = 0.95 ±0.04) indicating weaker shear thinning compared to the ancestor (*n* = 0.75 ±0.02; Table 3). The ancestor yAG48 differs in genotype from the reference strain yAG43 (Methods), and its colony material has a lower yield stress and consistency index (Tables 1 and 3); we did not investigate which genetic difference is responsible. Its maximal growth rate is also lower than that of the reference strain yAG43, possibly because of its mutator phenotype. Because all comparisons of the evolved clone are made against yAG48, with both strains characterized by the same methods, these differences do not affect the conclusions about the evolved phenotype.

**Table 3.** Measured rheological and growth parameters of the ancestral (yAG48) and evolved (yKR16) strains. Herschel–Bulkley parameters (*τ*_0_, *K*, and *n*) were fitted to independent replicate flow curves, maximal growth rates were obtained from time-lapse microscopy of microcolonies, and volumetric yields from final colony volumes (Methods). Uncertainties are standard deviations across replicates, except for the growth rates, for which they are bootstrap standard errors. These five parameters were used in the simulations of Fig. 8, with all others held at their reference values (Table 1).

| Parameter | yAG48 (ancestor) | yKR16 (evolved) |
|---|---|---|
| *τ*<sub>0</sub> | 1.6 ± 0.4 Pa | 0.8 ± 0.2 Pa |
| *K* | 13 ± 2 (Pa s<sup>0.75</sup>) | 11 ± 1 (Pa s<sup>0.95</sup>) |
| *n* | 0.75 ± 0.02 | 0.95 ± 0.04 |
| *r<sub>max</sub>* | 0.25 ± 0.02 h<sup>−1</sup> | 0.23 ± 0.01 h<sup>−1</sup> |
| *Y* | 1.5 ± 0.1 mm<sup>3</sup>/mg | 1.2 ± 0.1 mm<sup>3</sup>/mg |

Considered separately, the reduced growth rate and volumetric yield should slow radial expansion (Fig. 7), while the reduced yield stress should accelerate it. The change in flow index should have comparatively little effect, consistent with the low measured sensitivity to *n* above (Table 2) and with the companion paper’s finding that *n* drops out of the leading-order yield condition governing the front width in the yield-stress-dominated regime in which these colonies grow. To confirm this expectation and resolve which of the two opposing effects dominates overall, we simulated colony expansion using the full three-dimensional model with the complete set of measured ancestral and evolved parameters (*τ*_0_, *K, n, r*_*max*_, *Y* ), with the active-layer thickness following from Eq. (9) and *λ*_0_, and with all remaining parameters, including the surface tension *γ*, held fixed at their reference values in both simulations. In simulations, yKR16 fronts advanced about 12% faster than yAG48 fronts early in expansion and about 8% faster later (Fig. 8), comparable to the 13% ± 4% increase measured in the side-by-side competition assay. Within the model, the reduction in yield stress more than compensates for the accompanying reductions in growth rate and volumetric yield. The measured trait changes are thus sufficient to explain an increase in expansion speed comparable to that observed experimentally, supporting a mechanical contribution to the evolved phenotype.

**Fig 8.**
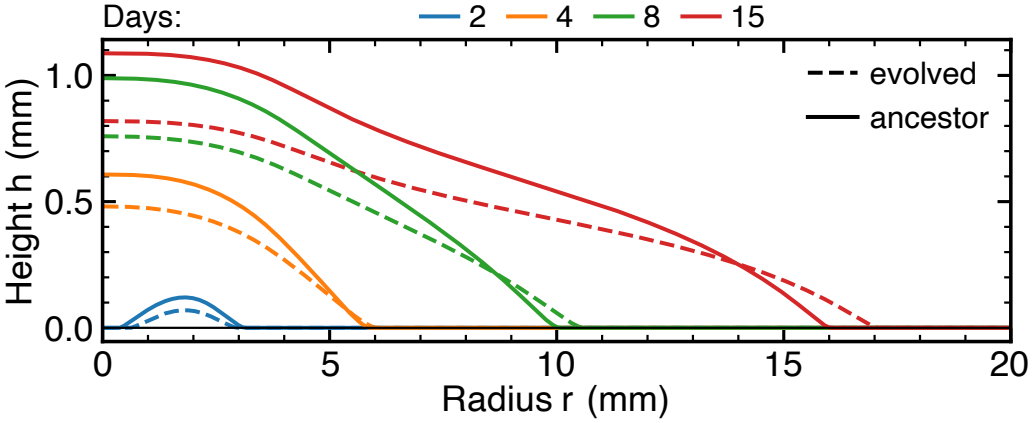
Simulated colony height profiles for the ancestral and evolved parameter sets. Radial height profiles *h*(*r*) from the axisymmetric model at the times indicated, using the measured growth rate, yield, and rheological parameters of each strain; all other parameters are identical between the two. Both simulations start from the same initial condition, so the profiles coincide at *t* = 0. The evolved colony is initially slower, reflecting its lower growth rate, and overtakes the ancestor at *t* *≈* 3 d. Following the initial transient, its front advances approximately 12% faster at earlier times, with the relative speed advantage decreasing to approximately 8% at later times.

These results show that repeated selection at the expanding colony frontier produced a fast-expanding lineage with altered macroscopic material properties. Simulations using its measured traits identify the reduction in yield stress as the main contributor to faster expansion, outweighing the opposing effects of reduced growth rate and volumetric yield.

## Discussion

Together, our measurements, continuum framework, and evolution experiment establish that yeast colonies are non-Newtonian, viscoplastic materials whose mechanical properties and growth traits jointly set how fast they colonize a surface, and that these mechanical properties can themselves evolve. The same framework that reproduces the expansion dynamics of wild-type colonies also shows how a change in rheology, accompanied by a detrimental change in growth rate and volumetric yield, produced faster expansion in the evolved strain, directly linking a colony’s rheology to its fitness during surface colonization. The three-dimensional simulations capture the transient dynamics of our experiments but yield no analytical expression for how expansion speed depends on the model parameters; the companion paper derives such expressions for the corresponding one-dimensional traveling-wave problem. The two settings differ in several respects. Experimental and simulated colonies are substantially thicker than traveling-wave fronts and expand not at constant speed but as a power law, *R*(*t*) *∝ t*^*α*^ with *α <* 1, consistent with the progressive depletion of a finite nutrient reservoir. Sublinear power-law expansion is widely observed, with exponents clustering near 1*/*2 across hundreds of soil-derived colonies [35]; it can also arise on an unbounded domain when biomass redistribution is limited by nutrient diffusion [36], whereas here the dependence of *α* on plate size points to the finite reservoir. The expansion exponent *α* increases with plate size both experimentally and in simulations, and the constant-velocity traveling wave is in fact recovered given enough time and space: a limit reached on sufficiently large domains but far beyond the plate sizes or timescales accessible experimentally. Despite these differences, the *relative* importance of the parameters is largely preserved: expansion speed is most sensitive to *r*_*max*_, followed by *Y, γ*, and *τ*_0_, while *K, n*, and *β*, which enter only through the mobility of material that has already yielded, matter only marginally, as in the traveling-wave analysis of the companion manuscript, where they drop out of the leading-order speed entirely. The transient regime thus alters the quantitative dependence of expansion speed on each parameter but leaves largely unchanged which parameters matter most. The weaker-than-linear dependence on *r*_*max*_ found here 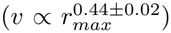 is also consistent with earlier measurements: Pirt [24] varied the maximal specific growth rate of *E. coli* colonies with sulfanilamide and reported that the radial expansion rate increased approximately as its square root. A power-law fit to the data in his Table 1 gives an exponent of 0.39 *±* 0.09 (SE; SI). Both descriptions exclude a linear dependence.

The simulations also predict how flow is organized within an expanding colony. Near the advancing front, shear is confined to a thin basal layer whose predicted thickness *ζ* is of order 1–10 *µ*m. This thickness is inferred from the simulated height and pressure gradient and therefore depends on the *h*_eff_ closure and the calibrated value of *λ*_0_. Reducing the slip length *β* thickens the yielded basal layer, yet varying *β* over three orders of magnitude changes the simulated expansion speed by only 4%. A smaller slip length reduces slip at a given basal shear rate. Near the yield threshold, however, a small fractional increase in ∥ ∇ *p* ∥ at nearly fixed colony thickness can produce a much larger fractional increase in *ζ*. Shear across this thicker layer can therefore compensate for reduced slip, so the overlying plug advances at nearly the same speed. As shown in the companion paper, this weak sensitivity to slip is consistent with the yield-stress-dominated regime, in which the yield condition sets the leading-order front width and biomass production over that width sets the rate of advance. In viscous thin-film models of biofilms, pressure-driven spreading shears the full colony depth [27, 29].

A yielded layer this thin is at the limit of what a continuum description can resolve, and the Herschel–Bulkley flux within it should be read as a coarse-grained account of basal rearrangements. Within thin-film theory, however, this structure is not anomalous: in any flowing viscoplastic film, *ζ* is not a true yield surface but the base of a pseudo-plug, stressed marginally above the yield stress and deforming weakly, and the leading-order flux used here remains valid in the yield-stress-dominated limit, with or without basal slip [45, 47]. The dynamics are therefore governed by the yielding condition, which depends on the depth-integrated force balance and does not require resolving the yielded layer. Together with the agreement between simulated and measured expansion, this supports the use of a continuum framework here.

Our model treats growth only as a mass source and uses the rheology of colony material harvested from plates and measured under conditions that did not sustain growth. Cell division can also promote rearrangements and relax stresses, potentially fluidizing cellular materials over long timescales [48]. How this mechanism modifies the rheology of yeast colonies remains unresolved. We are addressing this question in a separate study using discrete element method (DEM) simulations of growing and mechanically interacting yeast cells, which suggest Newtonian-like behavior at shear rates well below the growth rate. For our colonies, this regime would lie below *r*_*max*_ *≈* 10^*−*4^ s^*−*1^, beneath the range of our rheological measurements. Probing it experimentally would require measurements lasting several hours or longer to accumulate order-one strain, while maintaining controlled growth conditions and accounting for changes in the sample during the measurement. Within our continuum model, taking the plug near the front to move at about the front speed (*∼* 1 mm day^*−*1^) and neglecting slip, a basal layer of thickness *ζ ∼*1–10 *µ*m shears at a rate *∼*10^*−*3^–10^*−*2^ s^*−*1^, one to two orders of magnitude above the maximal growth rate, so growth-induced fluidization should have limited influence on the strongly sheared basal layer that controls expansion. Growth, however, extends above this layer: in the simulations, the metabolically active layer near the front is *h*_eff_ *≈*10– 50 *µ*m thick (Eqs. 9–10). Because glucose is supplied from the agar, the colony may thus be stratified into two layers: a growing layer near the substrate, which may be fluidized by cell division, and a nutrient-depleted upper layer that retains a yield stress similar to that measured here. In our model, a thin, more fluid layer near the substrate would act as an effective slip, so its additional mobility may be captured, at least in part, by the slip length *β*. Such stratification could also explain why colony height depends more strongly on orientation relative to gravity in the experiments than in the model: a more fluid basal layer would yield more easily under the colony’s weight than the yield-stress material we model. This picture remains to be tested.

Some aspects of colony expansion are not captured by our model. Because *S. cerevisiae* ferments glucose to ethanol even under aerobic conditions and later respires it once glucose is depleted [37], growth can continue at the colony center after local glucose exhaustion, which may explain the more gradual increase in height observed experimentally than predicted. This simplification does not, however, appear to compromise the model’s ability to capture radial expansion dynamics or nutrient depletion. The model and the scaling analysis of the companion paper led to the hypothesis that selection for faster colony expansion can act on the material properties of the colony, alone or in concert with growth traits. The evolution experiment supports this. Under selection on whole-colony expansion speed alone, the evolved clone had, relative to its ancestor, half the yield stress and a lower growth rate and volumetric yield, and simulations with the measured ancestral and evolved parameters predict an increase in expansion speed comparable to that observed. Although expansion speed is at least as sensitive to growth traits as to rheology (Table 2), adaptation proceeded through rheology: material properties shifted to accelerate expansion, whereas growth traits shifted to slow it.

One assumption in this comparison is that the surface tension *γ* did not change during evolution; we did not test this directly. Measuring *γ* for a yield-stress material is nontrivial, because residual stresses make conventional measurements return a protocol-dependent apparent value, and methods that isolate the equilibrium interfacial tension [49–51] have not yet been applied to colony material. Because our model represents the yield stress explicitly, the appropriate value of *γ* is this equilibrium one. For Carbopol, a model yield-stress material, measurements place this equilibrium surface tension within roughly 15% of that of water and find little or no dependence on yield stress across a broad range of *τ*_0_ [49, 51]. The agreement between the simulated and measured increases in expansion speed with *γ* held fixed shows that a change in *γ* is not required to account for the evolved phenotype. Moreover, although expansion speed is about as sensitive to surface tension as to yield stress (*v ∝γ*^0.29^ versus 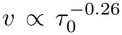 Table 2), a change in *γ* of approximately 15% would affect the predicted speed by only about 4%, comparable to the experimental variation in the competition assay. The measured twofold reduction in *τ*_0_, by itself, corresponds to an increase of roughly 20%.

The scaling analysis of the companion paper identifies the mechanism by which reduced yield stress and reduced growth traits pull expansion speed in opposite directions: in the yield-stress-dominated limit, spreading is set by the balance between capillary stress and the yield threshold, while growth rate and volumetric yield set the rate and amount of material supplied to the front. It thus predicts that the evolved reduction in *τ*_0_ should promote expansion, and the accompanying reductions in *r*_*max*_ and *Y* should oppose it, without predicting which effect wins in the experimental regime, where nutrient penetration, radial geometry, and a finite reservoir shift the parameter sensitivities from their asymptotic values. The full three-dimensional simulations resolve this balance directly: using the measured ancestral and evolved parameters, they reproduce the observed increase in expansion speed, showing that the reduction in yield stress was sufficient to outweigh the unfavorable changes in growth traits.

Physical transport, whether by fluid flow in dilute populations [13, 14, 52] or by growth-generated forces in dense colonies [7, 12, 53], can reshape the outcome of genetic competition relative to well-mixed expectations. At expanding colony frontiers, mechanical interactions can screen fitness differences arising from growth rate [7, 12], and variation in single-cell traits can affect competitive outcomes during colony expansion [53]. An evolution experiment in *Bacillus subtilis* selected for faster colony expansion over repeated transfers found that mutations in global regulators repeatedly reduced exopolysaccharide production or promoted filamentous growth [54], changes plausibly affecting colony rheology, although this was not measured directly. Our results show that selection for faster expansion can act directly on the material properties of the population itself, and, using an evolution experiment carried out over repeated rounds of selection, demonstrate that these properties can themselves evolve in response.

Several questions about this adaptation remain open: what cellular traits underlie the observed change in rheology, whether the other nine selected populations adapted through the same route, and how a rheological mutation of this kind becomes established in the first place. Because a given macroscopic change, such as a reduction in yield stress, could arise from many different underlying cellular changes (e.g., in cell wall composition, cell shape, or extracellular matrix production), identifying the molecular basis of the adaptation requires a genetic analysis that we report separately, which also addresses whether it recurred across populations.

Establishment is a different kind of question. As with mutations that increase growth rate, whose competitive advantage within a colony is mediated by the pressure field rather than intrinsic to the mutant cell [7], the fitness advantage identified here is a property of the surrounding material rather than of the mutant cell in isolation. A single mutant cell may differ from its neighbors in its cellular properties, but it does not by itself constitute a material with distinct rheology: its contribution to the coarse-grained mechanical properties of the front grows with the size of its lineage, and becomes appreciable only once the lineage occupies a sector large enough to affect the local stress state. While the lineage is still small, it is presumably subject to the strong genetic drift characteristic of expanding fronts, and its establishment may depend as much on the stochastic dynamics of sector formation and on mechanical interactions among neighboring genotypes at the frontier [7, 12, 26, 53] as on the eventual, whole-colony fitness advantage identified here. Determining how strongly the eventual colony-level advantage biases the fate of small mutant lineages, and whether establishment requires additional advantages at the scale of single cells, would connect the population genetics of expanding fronts to this continuum view.

More broadly, our results suggest that the material properties of microbial colonies, alongside the well-studied role of cellular growth and resource acquisition, constitute a distinct and consequential axis along which natural selection can act during surface colonization. Because non-motile growth on surfaces is a common lifestyle among bacteria and microbial fungi such as yeasts and molds, and because rheological properties are, in principle, readily tunable through mutations affecting cell-cell and cell-substrate interactions, mechanical adaptation of the kind demonstrated here may be a general, and currently underappreciated, feature of microbial evolution in surface-associated communities.

## Materials and Methods

### Strains and culture conditions

The *S. cerevisiae* strain used throughout this work is a “wild-type” strain (yAG43) with genetic background W303 and genotype *MATa can1-100, leu2-3,112, his3-11,15, ura3*Δ, *BUD4-S288C*. The evolutionary experiment was initialized using a derivative strain, yAG48, with genotype *MATa can1-100, pol3-L523D, ura3*Δ, *BUD4-S288C*. The evolved clone used in this study is yKR16. Colony growth assays were performed on Yeast-Peptone-Dextrose (YPD) plates containing 1% agar. Plates were prepared by pouring 25 mL of molten YPD agar into Petri dishes resting on a leveled surface, to ensure a uniform agar thickness, and were allowed to dry evenly in a vertical stack for 3 days. Unless otherwise stated, Petri dishes had an internal diameter of 86 mm. Strains were streaked from cryostocks onto YPD plates containing 2% agar and incubated at 30 ^*°*^C for two days. Single colonies were then used to inoculate liquid YPD cultures, which were incubated overnight at 30 ^*°*^C. The following day, 200 *µ*L of each culture were pelleted by centrifugation at 10,000 rpm for 1 min in a microcentrifuge and resuspended in 1 mL of sterile distilled water. A 2 *µ*L droplet of the resulting cell suspension was inoculated at the center of each YPD plate containing 1% agar. Each plate was individually sealed with Parafilm and placed in an airtight box containing a water reservoir to maintain a humid environment. The boxes were subsequently incubated at 30 ^*°*^C for the duration of the experiments. The volume of YPD-agar added was adjusted to maintain the same agar thickness as in the regular plates.

### Colony height measurements

The initial droplet diameter (4.2 *±* 0.2 mm) was measured using a bright-field zoom microscope (Zeiss Axio Zoom V.16) equipped with a 1X objective (Zeiss PlanNeoFluar Z 1.0x) at variable magnification, depending on zoom. We measured colony height in reflected light on the same zoom microscope: epi-illumination was delivered through a GFP filter cube with the emission filter removed, so that the excitation light reflected from the colony surface reached the camera. Heights were obtained by applying the microscope software’s autofocus to an array of positions distributed along a randomly selected diameter of each colony. To account for potential tilt and surface irregularities in the plate and agar, the height at one edge of the colony was defined as zero, while the height at the opposite edge was measured manually. The resulting background slope was used to estimate the surface tilt, which was then corrected for during post-processing.

### Determination of the volumetric yield on glucose

For the wild-type strain, volumetric yield was estimated from the temporal series of colony height profiles measured on the standard plates described above. Once the colony radius had ceased to vary appreciably, we used the corresponding height profile measured along a colony diameter and assumed axisymmetry, treating the colony as a solid of rotation about its vertical axis, and integrating the height profile to compute volume. For the ancestral and evolved strains, volumetric yield was measured using small Petri dishes (internal diameter 34.6 mm) poured with 1% agar YPD containing 2% dextrose, with agar volume adjusted to match the thickness of the standard plates. Plates were prepared, inoculated with a 10 *µ*L droplet of cell suspension, sealed, and incubated as described above. Colony expansion was monitored from bright-field images acquired with a Zeiss Axio Zoom V.16 equipped with a 0.5X objective. Once colony area remained unchanged for at least two consecutive days, colony height profiles were measured as described above, along four diameters spaced 45^*°*^ apart for ancestral colonies, which had strongly non-circular footprints, and two perpendicular diameters for evolved colonies, which were more nearly circular. A single top-down bright-field image of each colony’s full footprint in the *x*-*y* plane was also acquired. Colony volumes for the ancestral and evolved strains were reconstructed by combining the footprint images with the height profiles: a fine two-dimensional grid was generated over each colony’s area, with local height at each grid point interpolated between the two nearest measured diameters and scaled by radial position relative to the colony center. Total colony volume was calculated by integrating the reconstructed height field *h*(*x, y*) over the projected colony area.

### Glucose depletion measurements

Glucose depletion beneath and around the colony was measured by fluorimetrically quantifying glucose in agar plugs sampled at defined distances from the colony edge (AAT Bioquest Amplite Fluorimetric Glucose Quantitation Kit). Colonies of the wild-type strain yAG43 were inoculated as described above and grown at 30 ^*°*^C for either 7 or 14 days, with three independent colonies grown per timepoint. At the end of each growth period, the position of the colony edge was marked, the colony was scraped from the agar surface, and agar plugs (*∼* 1 mm radius, sampled through the full agar depth) were collected at multiple distances from the marked edge, spanning positions beneath the former colony and beyond it into uncolonized agar. Plugs were transferred to individual Eppendorf tubes and weighed to normalize the resulting glucose measurements by plug mass. Two controls were included: 1% agar YPD prepared without dextrose (no-glucose control) and 1% agar YPD without colony inoculation (no-colony control). Glucose standards were measured alongside the samples to generate a standard curve, used to convert fluorimetric signal to glucose concentration.

### Evolution experiment

Ten replicate populations of strain yAG48 were inoculated onto 1% YPD agar plates as described above and allowed to grow for 10 days. Following each growth period, cells were sampled from the colony perimeter using a sterile toothpick and resuspended in 300 *µ*L of sterile distilled water. A 2 *µ*L aliquot of the resulting cell suspension was used to initiate a new colony expansion on a fresh 1% YPD agar plate. Sterile glycerol was added to the remaining suspension to a final concentration of 20%, and the resulting suspensions were stored at *−* 75 ^*°*^C as glycerol stocks. This process was repeated for a total of 12 transfers. Following the 12th transfer, two clones forming fast-expanding sectors [7, 55] were isolated from each population and stored as clonal glycerol stocks. The evolved clone yKR16 was one of these clones.

### Pairwise competition assay

We adapted the colony collision assay of Korolev et al. [55]: colonies of the evolved (yKR16) and ancestral (yAG48) strains were inoculated 5.0 *±* 0.6 mm apart (center to center, mean *±* SD) and imaged immediately after inoculation and on day 5, after they had collided (*N* = 12 collisions). For each collision, we compared the distances traveled by the two fronts at mirror-symmetric positions relative to the collision interface and averaged their ratio over angle to estimate the relative expansion velocity *s* = *d*_evolved_*/d*_ancestor_ *−* 1 (SI). We report the mean and SD across collisions.

### Rheology measurements

Bulk rheology was measured on colony material using a parallel-plate rheometer (TA Instruments Discovery HR 30, 40 mm diameter smooth plate) at 23 ^*°*^C. *S. cerevisiae* strains were grown overnight in liquid YPD; 500 *µ*L of each culture was spread onto 1% agar YPD plates and grown for 4 days at 30 ^*°*^C, producing a lawn of colony material, which was scraped from the agar surface with a razor blade and loaded between the rheometer plates. In the companion manuscript, rheology was measured on material scraped from droplet-inoculated colonies grown for 10 days; the Herschel–Bulkley parameters of the lawn material used here agree quantitatively with those values, indicating that the measured properties depend neither on whether the material is harvested from lawns or colonies nor on its age between 4 and 10 days. After trimming excess sample to obtain a uniform edge, water was added to the top-plate well and the solvent trap was closed to limit evaporation. A preliminary gap-dependence study showed that the measured properties became independent of gap above 600 *µ*m; all subsequent measurements used an 800 *µ*m gap. Before each measurement, samples were presheared at 0.51 s^*−*1^ until a steady-state stress was reached, then rested for 40 s. Steady-state flow curves were collected using logarithmically spaced shear-rate ramps from 1 to 0.001 s^*−*1^ and, separately, from 0.001 to 1 s^*−*1^. The two directions produced overlapping flow curves, indicating no measurable hysteresis over this range. The Herschel–Bulkley parameters (*τ*_0_, *K, n*) were obtained by nonlinear least-squares fitting of Eq. (1) to each independently measured flow curve; we report the mean and standard deviation of the fitted parameters across *N* = 7 wild-type samples and *N* = 4 samples per ancestral or evolved strain. The fitted yield stress was used to set the constant stresses of subsequent creep tests, at geometrically spaced multiples of *τ*_0_ from 0.2*τ*_0_ to 6.4*τ*_0_, each applied for 100 s on a single loaded sample, with the same preshear and rest before each step, while recording the shear strain over time.

### Growth rate measurements

Maximal growth rates of the ancestral (yAG48) and evolved (yKR16) strains were measured by time-lapse microscopy of developing microcolonies. Single colonies from each strain were inoculated into liquid YPD medium and grown overnight at 30 ^*°*^C, then diluted and grown for a further 4–5 h to a density of approximately 10^5^ cells/mL. Cells were pelleted, resuspended in sterile water, and deposited as small droplets onto the surface of a 1% YPD-agar pad. The pad was mounted on an inverted microscope fitted with an environmental incubation system held at 30 ^*°*^C, and bright-field images of each developing microcolony were acquired at regular intervals. Cell number per microcolony was counted at four time points over approximately 3 h (*N* = 17 ancestral and *N* = 18 evolved microcolonies, from three biological replicates per strain). Growth rates were obtained from the slope of the logarithm of the pooled cell count against time, and uncertainties are bootstrap standard errors from resampling microcolonies with replacement (10^5^ replicates).

### Numerical integration

We integrated the axisymmetric equations numerically with a conservative finite-volume scheme, resolving the colony height on a radial grid and the glucose concentration on a radial-vertical grid spanning the agar depth, with explicit adaptive time stepping (SI).

### Use of AI tools

ChatGPT (OpenAI) and Claude (Anthropic) were used to refine the wording of the manuscript and to improve the simulation and analysis code. All AI-assisted text and code were reviewed and verified by the authors, who take full responsibility for the content of this work.

## Acknowledgments

We thank Andrea Bertozzi, Andrew Murray, Eric Dufresne, Jonathan Bauermann, Marco Fumasoni, Nan Xue, Pete Diamessis, and members of the Giometto group for insightful discussions. We thank Marco Giometto for access to computational resources. GM acknowledges support by a Boehringer Ingelheim Fonds (BIF) PhD fellowship. KR acknowledges support by a Cornell Sloan Fellowship and by the National Institute of General Medical Sciences of the NIH, United States of America under award no. F31GM151814. SH acknowledges support from the National Science Foundation under Grant No. CBET-1554044. AG acknowledges support by the National Institute of General Medical Sciences of the NIH, United States of America under award no. R35GM147493 and by the Human Frontier Science Program award no. RGEC28/2023.

## Footnotes

1 Non-integer powers of the shear rate are understood relative to a fixed reference shear rate; the corresponding dimensional factor is absorbed into the consistency index *K*.

2 *α* at *R*_plate_ = 43 mm differs slightly between this cohort and the reference-geometry measurement reported above; values are compared only within this second experiment.

3 The pressure additionally varies hydrostatically with depth within the film, *p*(*x, z*) = *p*(*x*) − *ρgz* (companion paper, SI), where *p*(*x*) is the substrate value given by Eq. (4). This depth dependence does not vary with *x* and therefore does not contribute to the lateral pressure gradient that drives flow, so Eq. (4) is the only part of the pressure field relevant to **U**.

4 Because only the combination 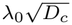 enters the model and *λ*_0_ is calibrated, we set *D*_*c*_ = *D* without loss of generality.

