## Supporting Information for "Yeast colonies are living yield-stress fluids whose rheology sets their expansion dynamics and is a target of selection"


### Axisymmetric model and nondimensionalization

The thin-film equations are derived in the SI of the companion paper. Here we give their axisymmetric form, which we integrated numerically. We take $z = 0$ at the colony–agar interface, so that the colony occupies $0 \leq z \leq h(r,t)$ and the agar $-h_{gel} \leq z \leq 0$, and consider a plate of radius $R_p$. The colony height $h(r,t)$ and the glucose concentration $c(r,z,t)$ obey

$$\frac{\partial h}{\partial t} = -\frac{1}{r}\frac{\partial}{\partial r}\big(rU\big) + r_{max}\,\phi(c_s)\,f(h,c_s), \tag{S1}$$

$$U = -\operatorname{sgn}(\partial_r p)\,\frac{n}{n+1}\,\frac{\zeta^{1/n}|\partial_r p|^{1/n}}{K^{1/n}}\left[h\left(\zeta + \beta\frac{n+1}{n}\right) - \frac{n}{2n+1}\zeta^2\right], \tag{S2}$$

$$p = -\gamma\,\frac{1}{r}\frac{\partial}{\partial r}\left(r\frac{\partial h}{\partial r}\right) \pm \rho g\,h, \qquad \zeta = \max\left(h - \frac{\tau_0}{|\partial_r p|}, 0\right), \tag{S3}$$

$$\frac{\partial c}{\partial t} = D\left[\frac{1}{r}\frac{\partial}{\partial r}\left(r\frac{\partial c}{\partial r}\right) + \frac{\partial^2 c}{\partial z^2}\right], \qquad -h_{gel} < z < 0, \tag{S4}$$

with $c_s = c|_{z=0}$, $\phi(c_s) = c_s/(c_s + k_M)$, and $f(h,c_s) = \min\big(h, h_{\text{eff}}(c_s)\big)$ as in Eq. (10) of the main text. Here the positive (negative) sign of $\rho g\,h$ applies to colonies grown with the agar surface facing upward (downward); the inverted orientation is used in all other experiments and simulations. The boundary conditions are

$$-D\left.\frac{\partial c}{\partial z}\right|_{z=0} = \frac{r_{max}}{Y}\,\phi(c_s)\,f(h,c_s), \qquad \left.\frac{\partial c}{\partial z}\right|_{z=-h_{gel}} = 0, \qquad \left.\frac{\partial c}{\partial r}\right|_{r=R_p} = 0, \qquad U|_{r=R_p} = 0, \tag{S5}$$

together with symmetry at $r = 0$.

We apply the same rescalings as the companion paper (its SI Eq. S58),

$$\begin{gathered} h = h_* H, \qquad t = T/r_{max}, \qquad (r,z) = \ell_{cap}(R,Z), \qquad \beta = B h_*, \qquad \zeta = \mathcal{Z} h_*, \\ c = c_\infty C, \qquad c_s = c_\infty C_{\text{surf}}, \qquad k_M = c_\infty K_M, \qquad F(H, C_{\text{surf}}) = f(h_* H,\, c_\infty C_{\text{surf}})/h_*. \end{gathered} \tag{S6}$$

The scales are identical to those of the companion paper. The height scale is the interior colony thickness $h_* = Y h_{gel} c_\infty$ (companion paper, Eq. 10 and SI Eq. S27), and the horizontal length scale is the capillary spreading length $\ell_{cap}^{1+3/n} = (\gamma/K)^{1/n} h_*^{1+2/n}/r_{max}$ (companion paper, Eq. 13 and SI Eq. S63). Unlike the depth-averaged description of the companion paper, the model here resolves the agar depth, which we scale by the same length $\ell_{cap}$. The equations become

$$\frac{\partial H}{\partial T} = -\frac{1}{R}\frac{\partial}{\partial R}\big(RQ\big) + \frac{C_{\text{surf}}}{C_{\text{surf}} + K_M}\,F(H, C_{\text{surf}}), \tag{S7}$$

$$Q = -\operatorname{sgn}(\partial_R P)\,\frac{n}{n+1}\,\mathcal{Z}^{1/n}|\partial_R P|^{1/n}\left[H\left(\mathcal{Z} + B\frac{n+1}{n}\right) - \frac{n}{2n+1}\mathcal{Z}^2\right], \tag{S8}$$

$$P = -\frac{1}{R}\frac{\partial}{\partial R}\left(R\frac{\partial H}{\partial R}\right) \pm Bo\,H, \qquad \mathcal{Z} = \max\left(H - \frac{T_0}{|\partial_R P|}, 0\right), \tag{S9}$$

$$\frac{\partial C}{\partial T} = \Delta\left[\frac{1}{R}\frac{\partial}{\partial R}\left(R\frac{\partial C}{\partial R}\right) + \frac{\partial^2 C}{\partial Z^2}\right], \qquad -H_{gel} < Z < 0, \tag{S10}$$

with

$$-\Delta \left.\frac{\partial C}{\partial Z}\right|_{Z=0} = H_{gel}\,\frac{C_{\text{surf}}}{C_{\text{surf}}+K_M}\,F(H,C_{\text{surf}}), \qquad F(H,C_{\text{surf}}) = \min\Big(H,\ \Lambda\sqrt{C_{\text{surf}}+K_M}\Big), \tag{S11}$$

and the remaining boundary conditions as above. The dimensionless groups are those of the companion paper: the Bond number $Bo = \rho g \ell_{cap}^2/\gamma$, the yield-capillary number $T_0 = \tau_0 \ell_{cap}^3/(\gamma h_*^2)$, and the slip number $B = \beta/h_*$ (its Eq. 14 and SI Eqs. S58 and S67); the flow index $n$; and $K_M = k_M/c_\infty$ and the diffusion number $\Delta = D/(r_{max}\ell_{cap}^2) = (\ell_{glu}/\ell_{cap})^2$, with $\ell_{glu} = \sqrt{D/r_{max}}$ (its Eq. 15 and SI Eq. S69). In addition, the axisymmetric model involves the rescaled agar depth $H_{gel} = h_{gel}/\ell_{cap}$, the rescaled plate radius $R_p/\ell_{cap}$, and the active-layer parameter

$$\Lambda = \frac{\lambda_0}{h_{gel}}\sqrt{\frac{D_c}{r_{max}\,Y\,c_\infty}}, \tag{S12}$$

so that $\Lambda\sqrt{C_{\text{surf}}+K_M} = h_{\text{eff}}/h_*$; as in the main text, we set $D_c = D$. The combination $H + H_{gel}^{-1}\int_{-H_{gel}}^{0} C\,dZ$, integrated over the plate, is conserved exactly.

### Numerical integration

We integrated the axisymmetric equations above in nondimensional form, with the colony height resolved on a one-dimensional radial grid and the glucose concentration on a two-dimensional radial–vertical grid spanning the full agar depth. All spatial derivatives were discretized in finite-volume form: fluxes were evaluated at cell faces, weighted by the face radius, and differenced, so that the scheme conserves total material discretely. Cell centers were placed at $r_i = (i+\frac{1}{2})\Delta r$ and faces at $r_{i+1/2} = (i+1)\Delta r$, so the innermost face lies at $r = 0$ and carries zero weight, enforcing the no-flux condition on the axis. The grid spacings were $\Delta r \approx 25\ \mu\text{m}$ in the radial direction and $\Delta z \approx 0.2$ mm in the vertical direction. Colony spreading was computed from the Herschel–Bulkley flux, with the pressure gradient obtained from the colony-height curvature and the hydrostatic contribution, and with the yielded-layer thickness evaluated at cell faces. Glucose diffusion in the agar was coupled to uptake at the colony–agar interface through the glucose-dependent surface flux and the active-layer thickness $h_{\text{eff}}$.

Time integration was explicit, with an adaptive step size. Once the colony yields, the time step is set by the surface-tension term in the pressure, which makes the flux a nonlinear fourth-order diffusion in $H$ and dominates the hydrostatic contribution by four orders of magnitude at this grid spacing. We used

$$\Delta T = 2\sigma\left[\max_i D_4\left(\frac{16}{\Delta R^4}+\frac{4|Bo|}{\Delta R^2}\right)\right]^{-1}, \tag{S13}$$

where $D_4 = |\partial Q/\partial(\partial_R P)|$ is the local coefficient of the fourth-order diffusion, evaluated on the grid including the dependence of $\mathcal{Z}$ on $\partial_R P$, $\Delta R$ is the radial grid spacing, and $\sigma = 0.3$. Since $D_4$ vanishes where the colony is unyielded, the step is limited by nutrient transport alone before yielding begins. Glucose was advanced with its own, far less restrictive, explicit diffusion limit: the uptake flux was held fixed over a window of colony time steps and the glucose field updated once per window with the accumulated interval. Total material (biomass plus yield-scaled nutrient) was monitored throughout as a check on the implementation.

### Pairwise competition assay

We estimated the relative expansion velocity of evolved (yKR16) versus ancestral (yAG48) colonies by adapting the colony collision assay of Korolev et al. (2012, ref. 55 of the main text), replacing its geometric construction with a reconstruction of front displacement from the initial and final colony outlines. Colonies of the evolved and ancestral strains were inoculated adjacent to one another (mean initial center-to-center distance $5\,\text{mm} \pm 0.6\,\text{mm}$, SD) and allowed to expand until they collided ($N = 12$ collisions), with the relative expansion velocity reconstructed from images taken immediately after inoculation and after collision. The initial perimeter of each colony was digitized and represented as a closed, periodic interpolating spline, preserving genuine deviations from circularity; the centroid of this curve served as the reference point for that colony. To compare the two colonies at spatially corresponding locations, we defined a shared angular coordinate $\theta$ about the axis connecting the two colony centroids, such that $\theta$ for the evolved and $\pi - \theta$ for the ancestor strain identify mirror-symmetric positions relative to the collision interface. At each $\theta$, rays were cast from each colony's centroid to its final free boundary. The distance traveled by that colony's front was defined as the arc length of the shortest cubic Hermite curve connecting this final boundary point to a point on the initial perimeter within $20^\circ$ of the ray direction (about the colony centroid), rather than the straight-line (chord) distance; this curve was constrained to depart the initial perimeter orthogonally and to arrive at the final boundary orthogonally. Because the intervening front trajectories were not observed, this construction provides a geometric estimate of displacement rather than a unique reconstruction of front motion. The endpoint-normal constraints are motivated by locally normal front propagation, while the cubic Hermite interpolation allows curved paths between the observed boundaries. The resulting relative expansion estimate was comparable to that obtained using the published colony collision method of Korolev et al. (2012, ref. 55 of the main text), indicating that the inferred advantage does not depend strongly on this reconstruction. The relative expansion velocity at each angle was defined as $s(\theta) = d_{\text{evolved}}(\theta)/d_{\text{ancestor}}(\pi - \theta) - 1$, where $d_{\text{evolved}}$ and $d_{\text{ancestor}}$ are the distances traveled by the two fronts at mirror-symmetric positions. For each collision, $s(\theta)$ was averaged over all sampled angles to obtain a single collision-level estimate of selective advantage. We report the mean and SD across the 12 collision-level estimates, with the SD capturing variation among replicate collision measurements.

### Basal stress and growth orientation

In the lubrication approximation, the shear stress at the colony base is $\tau_b = h\,|\nabla p|$ (see the SI of the companion paper), with

$$\nabla p = -\gamma\,\nabla(\nabla^2 h) \pm \rho g\,\nabla h, \tag{S14}$$

where the upper (lower) sign applies when the agar surface faces upward (downward), so that gravity presses the colony against the agar (pulls it away from the agar). For height variations $\Delta h$ over a lateral distance $\ell$, the capillary and gravitational contributions scale as

$$\tau_\gamma \sim \gamma\,h\,\frac{\Delta h}{\ell^3}, \qquad \tau_g \sim \rho g\,h\,\frac{\Delta h}{\ell}, \qquad \frac{\tau_g}{\tau_\gamma} \sim \left(\frac{\ell}{\ell_c}\right)^2, \tag{S15}$$

with $\ell_c = \sqrt{\gamma/(\rho g)} \approx 2.6$ mm. In the colony interior, the height varies over the colony radius, $\ell \sim R_{\text{col}} \approx 17$ mm, with $h \sim \Delta h \sim 1$ mm (Fig. 3). This gives $\tau_g \sim \rho g h^2/R_{\text{col}} \approx 0.6$ Pa and $\tau_\gamma \sim 0.01$ Pa, both below $\tau_0$: the interior is not expected to yield in either orientation. Flow is instead confined to the colony edge, where the height varies over distances shorter than $\ell_c$, so that capillarity dominates the stress that drives spreading. Gravity nevertheless contributes a fraction of order $(\ell/\ell_c)^2$ of this stress, and it adds to the capillary stress when the agar faces upward and opposes it when the agar faces downward. Growth orientation is therefore expected to affect colony expansion modestly and in opposite directions, consistent with our experiments and simulations (main-text Figs. 3 and 6).

### Reanalysis of data from Pirt (1967)

Colony radial expansion velocities and maximum specific growth rates for *Escherichia coli* B3 were taken from Table 1 of Pirt (1967, ref. 24 of the main text), where the maximum specific growth rate (their $\alpha_m$, our $r_{max}$) was varied with sulfanilamide, either alone or together with *p*-aminobenzoic acid, and the initial colony radial growth rate (their $K_r$, our expansion velocity $v$) was measured on plates. The two rows lacking a reported $r_{max}$ were excluded. We fitted $\log v$ against $\log r_{max}$ by least squares, sharing a single exponent between the two experimental blocks while allowing each its own prefactor, since their uninhibited baselines differ. This gives $v \propto r_{max}^{k}$ with $k = 0.39 \pm 0.09$ (SE).
